# Structural and Functional Characterization of *rpoB* mutations I491F and V170F *in Mycobacterium tuberculosis*

**DOI:** 10.64898/2026.12.18.775050

**Authors:** Justice Ohene Amofa, William Boateng, Justice T. Ngom, Kevin Cissy Nabukeera, Sikhulile Moyo, Marisa Klopper, Robin Warren, Elizabeth M. Streicher, Tuelo Mogashoa

**Author notes:** Corresponding authors: Tuelo Mogashoa, Justice T. Ngom.

## Abstract

Rifampicin-resistant tuberculosis (RR-TB) poses a significant challenge to global TB control, especially in regions with high HIV burden. While most rifampicin resistance in *Mycobacterium tuberculosis (Mtb)* is attributable to mutations within the rifampicin resistance-determining region (RRDR) of the *rpoB* (RNA polymerase β-subunit) gene, resistance-conferring mutations outside this region, notably I491F and V170F, are increasingly recognized as diagnostically significant. Because several widely used molecular assays primarily target the RRDR, mutations outside this region may remain undetected, potentially leading to false rifampicin-susceptible results. This study investigates the structural and functional consequences of the I491F and V170F mutations in the *Mtb rpoB*. By combining *in silico* structural modelling, drug-binding analysis, and phenotypic drug susceptibility testing (pDST), we explore how these mutations alter RNA polymerase structure, disrupt rifampicin binding, and affect drug resistance profiles. Our findings demonstrate that both I491F and V170F mutations induce significant conformational changes in the rifampicin-binding pocket, potentially reducing drug affinity and contributing to diagnostic escape. These findings highlight a critical limitation of the current routine TB diagnostic assays, which may fail to detect non-RRDR mutations. They further highlight the importance of integrating sequencing-based approaches into TB diagnostic and surveillance strategies to improve the detection of non-RRDR mutations. Overall, this study provides insights into the structural mechanisms of rifampicin resistance and highlights the need to strengthen diagnostic approaches to ensure more comprehensive detection of resistance-associated mutations, inform appropriate treatment decisions and support efforts to curb the transmission of drug-resistant *Mtb* strains.

## 1. Introduction

Tuberculosis (TB) remains a major public health challenge and a leading cause of infectious disease-related morbidity and mortality despite significant advances in diagnosis, treatment and prevention. In 2025, an estimated 10.6 million people developed TB, and approximately 1.13 million died from the disease, highlighting its persistent global public health burden (WHO, 2026). Although drug-susceptible TB is treatable with established first-line regimens, the emergence and ongoing transmission of drug-resistant *Mycobacterium tuberculosis* (*Mtb*) pose a major challenge to global TB control efforts (WHO, 2013). Of particular concern is resistance to rifampicin, a key bactericidal component of standard TB treatment regimens.

Rifampicin exerts its antibacterial activity by binding to the β-subunit of DNA-dependent RNA polymerase (RNAP), encoded by the *rpoB* gene, thereby inhibiting RNA synthesis and bacterial replication (Zhang *et al*., 2024). Rifampicin resistance is predominantly associated with mutations within the rifampicin resistance-determining region (RRDR) of *rpoB*. These mutations can alter the structural conformation of the rifampicin-binding pocket, reducing the drug’s binding affinity and compromising its ability to inhibit transcription (Zhang *et al*., 2024). The development of rapid molecular diagnostic tools, including the GeneXpert MTB/RIF and GeneXpert MTB/RIF Ultra assays, has substantially improved the timely detection of TB and rifampicin resistance. However, because these assays primarily target the *rpoB* RRDR, resistance-conferring mutations occurring outside this region may escape detection (Add reference). Consequently, isolates carrying such mutations may be incorrectly classified as rifampicin-susceptible, potentially resulting in inappropriate treatment and continued transmission of rifampicin-resistant strains (Add reference).

Among the non-RRDR mutations gaining clinical significance are I491F and V170F in the *rpoB* gene, both associated with rifampicin resistance (Ei *et al*., 2025). Their location outside the region routinely targeted by commonly used molecular assays presents a significant diagnostic challenge. The I491F mutation has been documented in multiple geographical settings, raising concerns regarding the circulation and transmission of rifampicin-resistant strains that may remain undetected by routine molecular diagnostics (Vambe *et al*., 2026; Barilar *et al*., 2024). Recent evidence from Botswana further highlights this diagnostic limitation, with *Mtb* isolates harbouring either I491F or V170F being classified as rifampicin-susceptible by routine molecular assays despite phenotypic confirmation of rifampicin resistance (Mogashoa *et al*., 2026). These findings highlight the clinical significance of I491F or V170F mutations and the need for more comprehensive diagnostic approaches that can detect resistance-associated mutations beyond the RRDR.

Despite growing evidence linking I491F and V170F to rifampicin resistance, the structural and functional mechanisms through which these mutations alter RNA polymerase remain poorly understood. In particular, their effects on the rifampicin-binding pocket, drug-binding affinity, and broader drug resistance profiles, including potential for cross-resistance to other anti-TB drugs, remain poorly understood. Structural evidence alone is insufficient to establish the clinical significance of these mutations. Functional characterisation through phenotypic drug susceptibility testing (pDST) is required to determine their effects on rifampicin minimum inhibitory concentrations (MICs) and bacterial growth characteristics. Non-canonical resistance mutations may produce subtle shifts in MICs that potentially complicate phenotypic susceptibility classification and influence treatment decisions (Jamieson *et al*., 2014; CRyPTIC Consortium, 2024). Furthermore, evaluating growth characteristics can additionally provide insights into the potential fitness consequences associated with these mutations. Such effects may influence the persistence and transmission of resistant strains, while compensatory mechanisms could potentially mitigate fitness costs and facilitate their continued circulation.

Integrating *in silico* structural modelling with phenotypic characterization therefore provides a complementary framework for investigating molecular and functional consequences of I491F and V170F mutations. Structural modelling can assess mutation-induced changes in RNAP conformation and the rifampicin-binding environment, while phenotypic testing can establish their effects on rifampicin susceptibility and bacterial growth. Linking these molecular predictions with experimental observations may clarify the mechanisms through which I491F and V170F contribute to rifampicin resistance and define their functional significance. A better understanding of these non-RRDR mutations could ultimately support refinement of molecular diagnostic strategies and strengthen surveillance approaches for detecting and controlling rifampicin-resistant TB. This study aimed to investigate the structural and functional effects of the I491F and V170F mutations in *Mtb*. Computational modelling and molecular docking were used to assess their effects on *rpoB* structure and rifampicin binding, while phenotypic testing evaluated associated MICs and growth characteristics. Together, these analyses sought to clarify the contribution of these non-RRDR mutations to rifampicin resistance and their potential diagnostic implications.

## 2. Materials and Methods

### 2.1 Study Design

This study was designed as a follow-up investigation of the structural and functional effects of non-RRDR *rpoB* mutations I491F and V170F in *Mtb*. It built on the findings of Mogashoa *et al*. (2026), who identified these mutations in nine clinical isolates from Botswana that were initially classified as rifampicin-susceptible by routine molecular assays but subsequently confirmed as rifampicin-resistant by phenotypic drug susceptibility testing. Five isolates harboured I491F, while four harboured V170F.

An integrated genomic and computational approach was used to investigate the potential mechanisms underlying this genotypic–phenotypic discordance. The genomic component involved characterization of the target mutations and their genetic backgrounds, while structural modelling and molecular docking were used to investigate potential effects on RNAP structure and rifampicin interactions. Available phenotypic susceptibility data were considered alongside the computational findings.

The analysis used genomic data associated with the original investigation, available through the European Nucleotide Archive under accession PRJEB83872. The overall analytical workflow, integrating genomic characterization, structural modelling, molecular docking, and phenotypic interpretation, is summarized in **Figure 1**. Further details of the study population, data sources, and analytical procedures are provided in the **Supplementary Methods (1.Study design and rationale)**.

**Figure 1.**
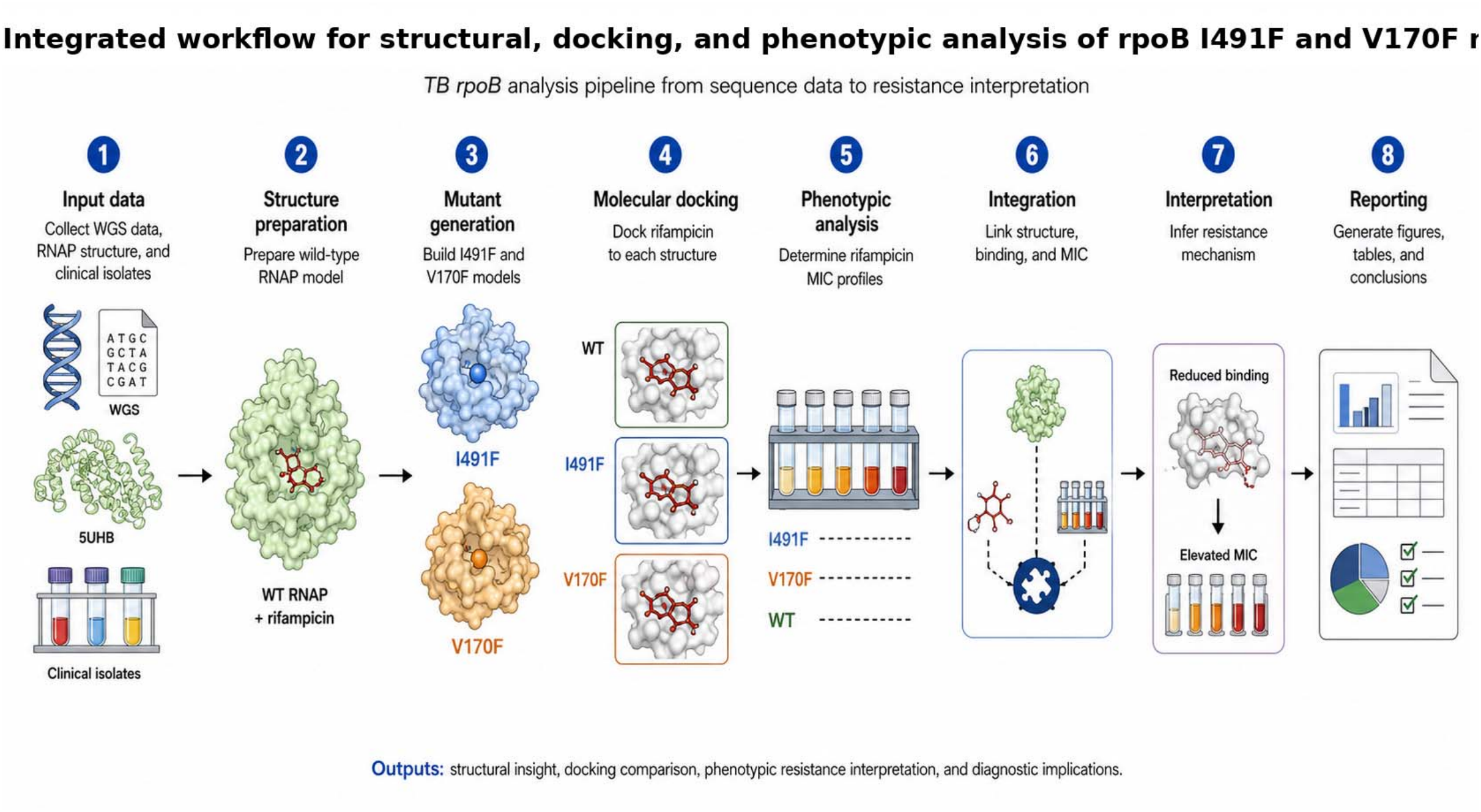
Integrated workflow for structural, docking, and phenotypic characterization of *rpoB* I491F and V170F mutations. The schematic summarizes the study sequence from genomic and structural input through mutant generation, rifampicin docking, phenotypic analysis, integration, interpretation, and reporting. *Source: Authors’ workflow and analysis*.

### 2.2 Data and Samples

This study used a curated dataset of *Mtb* whole-genome sequencing (WGS) data to investigate the structural relevance of the non-canonical *rpoB* mutations I491F and V170F. Sample selection built on the findings of Mogashoa *et al*. (2026), who reported that these mutations were associated with rifampicin resistance despite initial susceptibility classifications by routine molecular diagnostic assays.

The dataset comprised 22 mutation-positive samples, including 16 carrying *rpoB* I491F and six carrying *rpoB* V170F. Mutation status was determined from WGS-derived variant calls, with the observed codons confirming the corresponding phenylalanine substitutions. Available metadata included sample identifiers, lineage and sublineage, spoligotype, drug-resistance classification, and suitability for structural modelling.

The samples represented multiple genetic backgrounds, predominantly lineages 1, 2, and 4, and included multidrug-resistant and extensively drug-resistant tuberculosis classifications. Six representative samples were selected for structural modelling based on mutation type, lineage diversity, resistance profile, and metadata completeness. The wild-type RNAP structure served as the reference for comparative structural analyses.

Detailed information on the genomic dataset, sample identifiers, mutation confirmation, metadata, resistance classifications, and representative-sample selection is provided in the **Supplementary Methods (2.Data source and sample selection**). Sample characteristics and the representative isolates are summarized in **Table 1**, while phylogenetic relationships and genomic annotations are presented in **Figure 2**.

**Table 1.** Characteristics of WGS-confirmed *Mycobacterium tuberculosis* samples carrying rpoB I491F and V170F mutations and structural-model selection status.

| **SAMPLE** | **MG** | **MUTATION** | **OBSERVED_CODON** | **OBSERVED_AA** | **MAIN_LINEAGE** | **SUB LINEAGE** | **SPOLIGOTYPE** | **DRUG_SUMMARY** | **ANALYSIS_GROUP** | **PRIORITY_FOR STRUCTURE** | **REF_FOR_MODELING** | **NOTES** |
|---|---|---|---|---|---|---|---|---|---|---|---|---|
| ERR4020182 | I491F | I491F | TTC | F | lineage4 | lineage4. lineage4.4.1.1; lineage4.3.4.2.1 | LAM;T;S;X;H | MDR | mutant | yes | yes | Selected |
| ERR4020183 | I491F | I491F | TTC | F | lineage4 | lineage4.lineage4.4.1.1 | LAM;T;S;X;H | MDR | mutant | yes | no |  |
| ERR4020184 | I491F | I491F | TTC | F | lineage4 | lineage4.lineage4.4.1.1 | LAM;T;S;X;H | MDR | mutant | yes | no |  |
| ERR4020185 | I491F | I491F | TTC | F | lineage4 | lineage4.lineage4.4.1.1 | LAM;T;S;X;H | MDR | mutant | yes | no |  |
| ERR4020186 | I491F | I491F | TTC | F | lineage4 | lineage4.lineage4.4.1.1 | LAM;T;S;X;H | MDR | mutant | yes | no |  |
| ERR4020187 | I491F | I491F | TTC | F | lineage4 | lineage4.lineage4.4.1.1 | LAM;T;S;X;H | MDR | mutant | yes | no |  |
| ERR4020188 | I491F | I491F | TTC | F | lineage4 | lineage4.lineage4.4.1.1 | LAM;T;S;X;H | MDR | mutant | yes | no |  |
| ERR4020189 | I491F | I491F | TTC | F | lineage4 | lineage4.lineage4.4.1.1 | LAM;T;S;X;H | MDR | mutant | yes | no |  |
| ERR775314 | I491F | I491F | TTC | F | lineage4 | lineage4.lineage4.1.1.3 | LAM;T;S;X;H | MDR | mutant | yes | no |  |
| ERR775322 | V170F | V170F | TTC | F | lineage4 | lineage4.lineage4.1.1 | LAM;T;S;X;H | XDR | mutant | yes | yes | Selected |
| ERR779907 | I491F | I491F | TTC | F | lineage4 | lineage4.lineage4.3.3 | LAM;T;S;X;H | MDR | mutant | yes | no |  |
| ERR779919 | V170F | V170F | TTC | F | lineage4 | lineage4.lineage4.1.1 | LAM;T;S;X;H | MDR | mutant | yes | yes | Selected |
| SAMN28463015 | I491F | I491F | TTC | F | lineage1 | lineage1.lineage1.1.2 | EAI | MDR | mutant | yes | yes | Selected |
| SAMN28463016 | I491F | I491F | TTC | F | lineage2 | lineage2.lineage2.2.1.1 | Beijing | XDR | mutant | yes | yes | Selected |
| SAMN31143431 | I491F | I491F | TTC | F | lineage2 | lineage2.lineage2.2.1 | Beijing | MDR | mutant | yes | no |  |
| SAMN37527066 | I491F | I491F | TTC | F | lineage2 | lineage2.lineage2.2.1 | Beijing | MDR | mutant | yes | no |  |
| SAMN37527095 | V170F | V170F | TTC | F | ** | ** | ** | ** | mutant | yes | no | ** |
| SRR13870419 | I491F | I491F | TTC | F | lineage4 | lineage4.lineage4.1.1 | LAM;T;S;X;H | XDR | mutant | yes | no |  |
| SRR19276633 | I491F | I491F | TTC | F | lineage4 | lineage4.lineage4.3.3 | LAM;T;S;X;H | MDR | mutant | yes | no |  |
| SRR19276634 | V170F | V170F | TTC | F | lineage4 | lineage4.lineage4.3.3 | LAM;T;S;X;H | MDR | mutant | yes | yes | Selected |
| SRR19276637 | V170F | V170F | TTC | F | lineage4 | lineage4.lineage4.3.3 | LAM;T;S;X;H | MDR | mutant | yes | no |  |
| SRR19276640 | V170F | V170F | TTC | F | lineage4 | lineage4.lineage4.1.1 | LAM;T;S;X;H | MDR | mutant | yes | no |  |

*Source: Authors’ analysis of the WGS/sample metadata described in this study. Abbreviations retained from the original table: DR, drug resistance; MG, mutation group. “\*\*” denotes missing TB-Profiler information as stated in the manuscript.*

**Figure 2.**
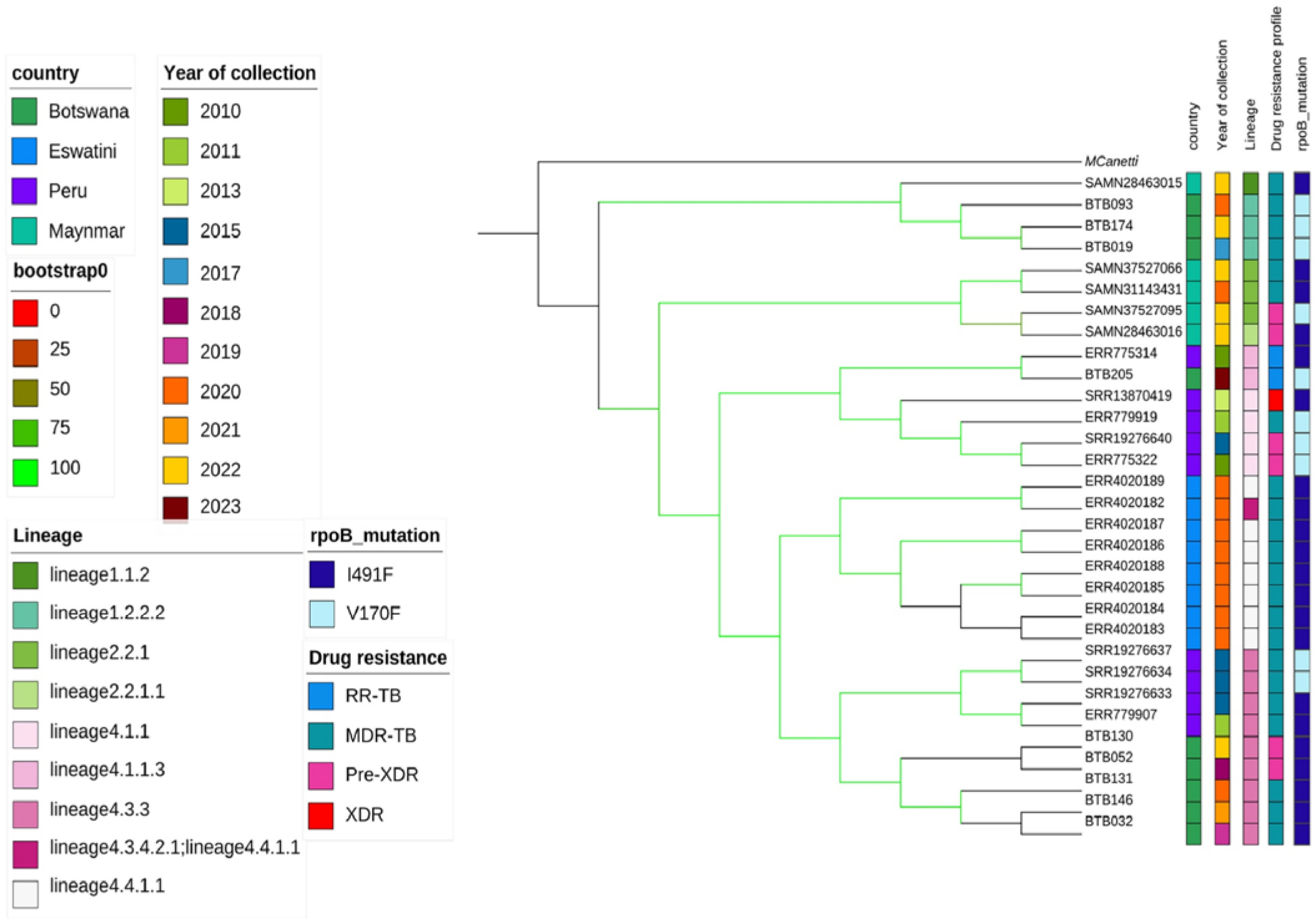
Phylogenetic relationships and genomic characteristics of WGS-confirmed *rpoB* I491F and V170F samples. The phylogenetic tree is displayed with available country, year of collection, lineage, mutation group, and drug-resistance annotations (Mogashoa *et al.,* 2026). *Source: Authors’ phylogenetic analysis of the WGS dataset described in this study*.

### 2.3 Structural Modeling and Mutation Mapping

We retrieved the *Mtb* RNAP crystal structure (PDB ID: 5UHB) from the RCSB Protein Data Bank and used it as the structural template to map the *rpoB* mutations V170F and I491F. The structure provided a reference for examining the spatial relationship between the target residues and the rifampicin-binding pocket (Lin *et al*., 2017). We prepared the wild-type structure for analysis and generated single-point mutant models by substituting valine at position 170 and isoleucine at position 491 with phenylalanine.

We aligned wild-type and mutant structures to compare conformations, with particular attention to the local environments around the substitutions and the rifampicin-binding region. We assessed structural differences using root mean square deviation (RMSD) and visual inspection of residue positioning and potential changes in local interactions. We interpreted the predicted structural effects in the context of the non-RRDR locations of the target mutations and their reported association with rifampicin resistance (Beckert *et al*., 2020; Modongo *et al*., 2023; Barilar *et al*., 2024; Ei *et al*., 2025).

Figure 3 shows the prepared wild-type structure, and **Figure 4** illustrates the positions of V170 and I491 relative to the rifampicin-binding region. Comparative structural overlays and associated metrics are presented in **Figure 5** and **Tables 2–3**. Further details of structure preparation, mutation mapping, mutant model generation, and comparative structural analysis are provided in the **Supplementary Methods (3. Structural template selection and preparation**).

**Figure 3.**
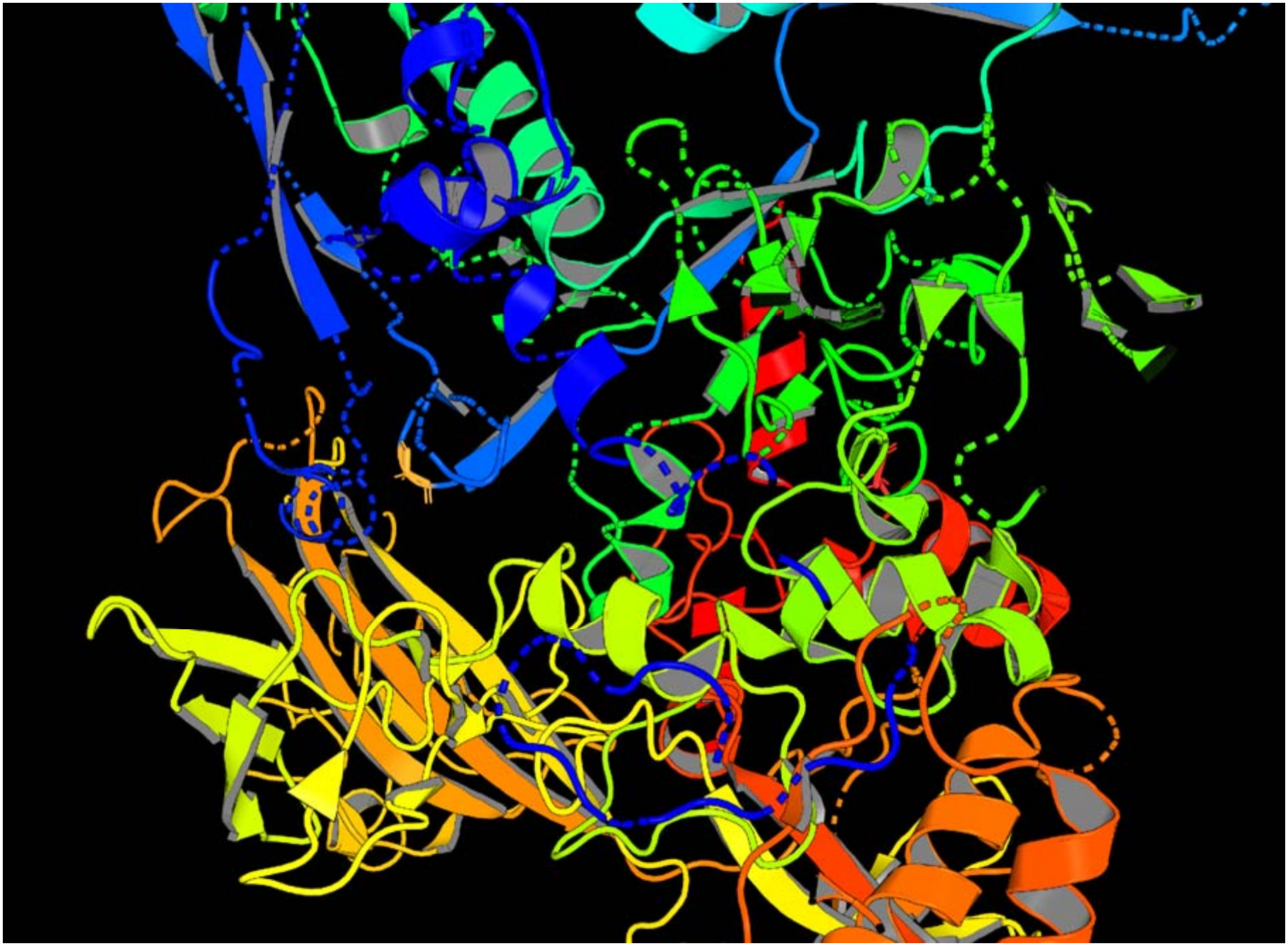
Preparation of the *Mycobacterium tuberculosis* RNAP structural template and localization of residues V170 and I491. The wild-type RNAP complex was prepared from PDB ID 5UHB and visualized to identify the two non-RRDR mutation sites relative to the rifampicin-bound complex. *Source: Generated by the authors using the RCSB Protein Data Bank structure PDB ID 5UHB (Lin et al., 2017); visualization prepared in ChimeraX as indicated in the original manuscript*.

**Figure 4.**
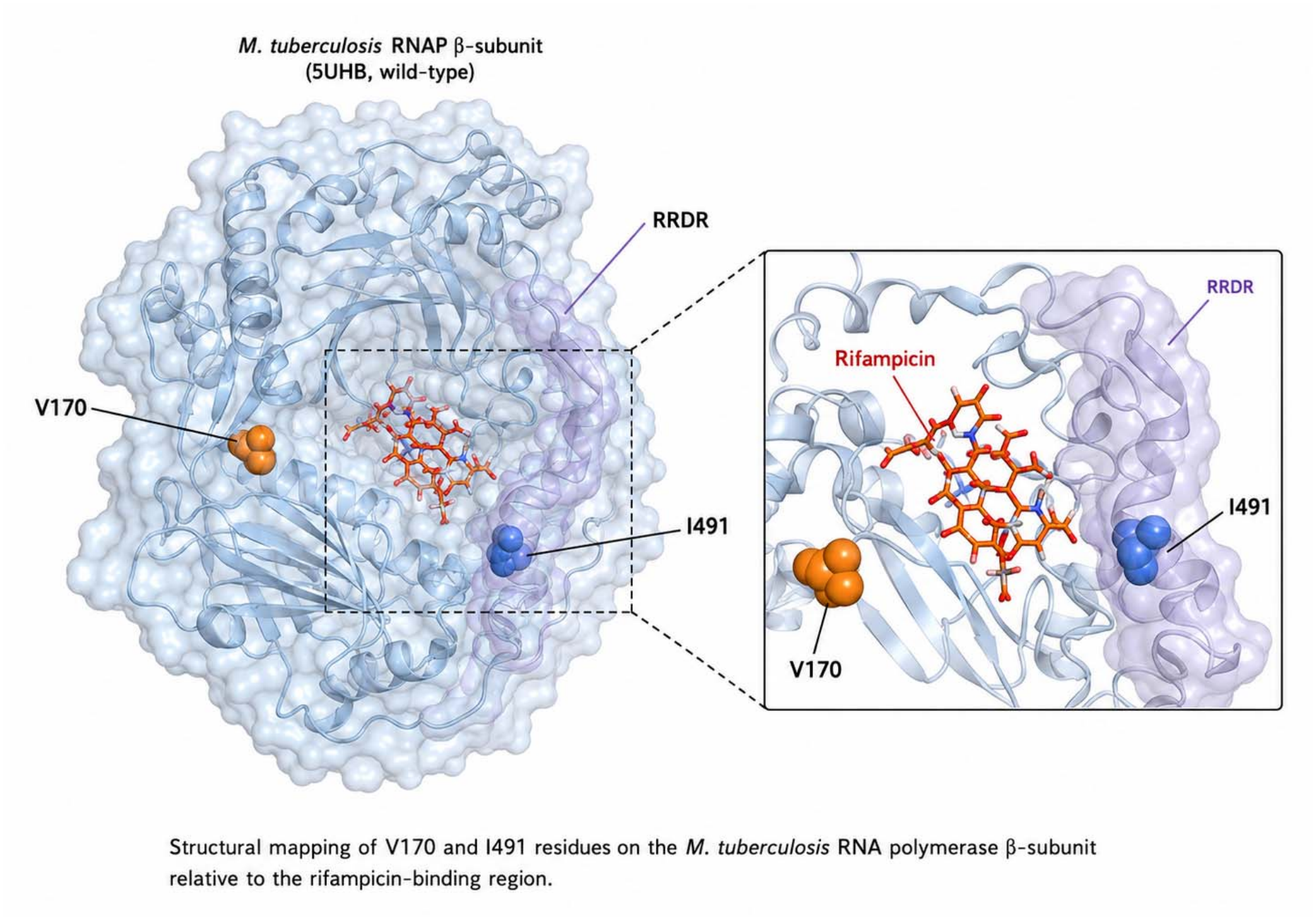
Mutation mapping on the *Mycobacterium tuberculosis* RNAP β-subunit. The 5UHB-derived wild-type RNAP model shows residues V170 and I491, the rifampicin resistance-determining region (RRDR), and rifampicin. The inset highlights the spatial relationship of the two residues to the rifampicin-binding region. *Source: Generated by the authors using RCSB PDB structure 5UHB (Lin et al., 2017)*.

**Figure 5.**
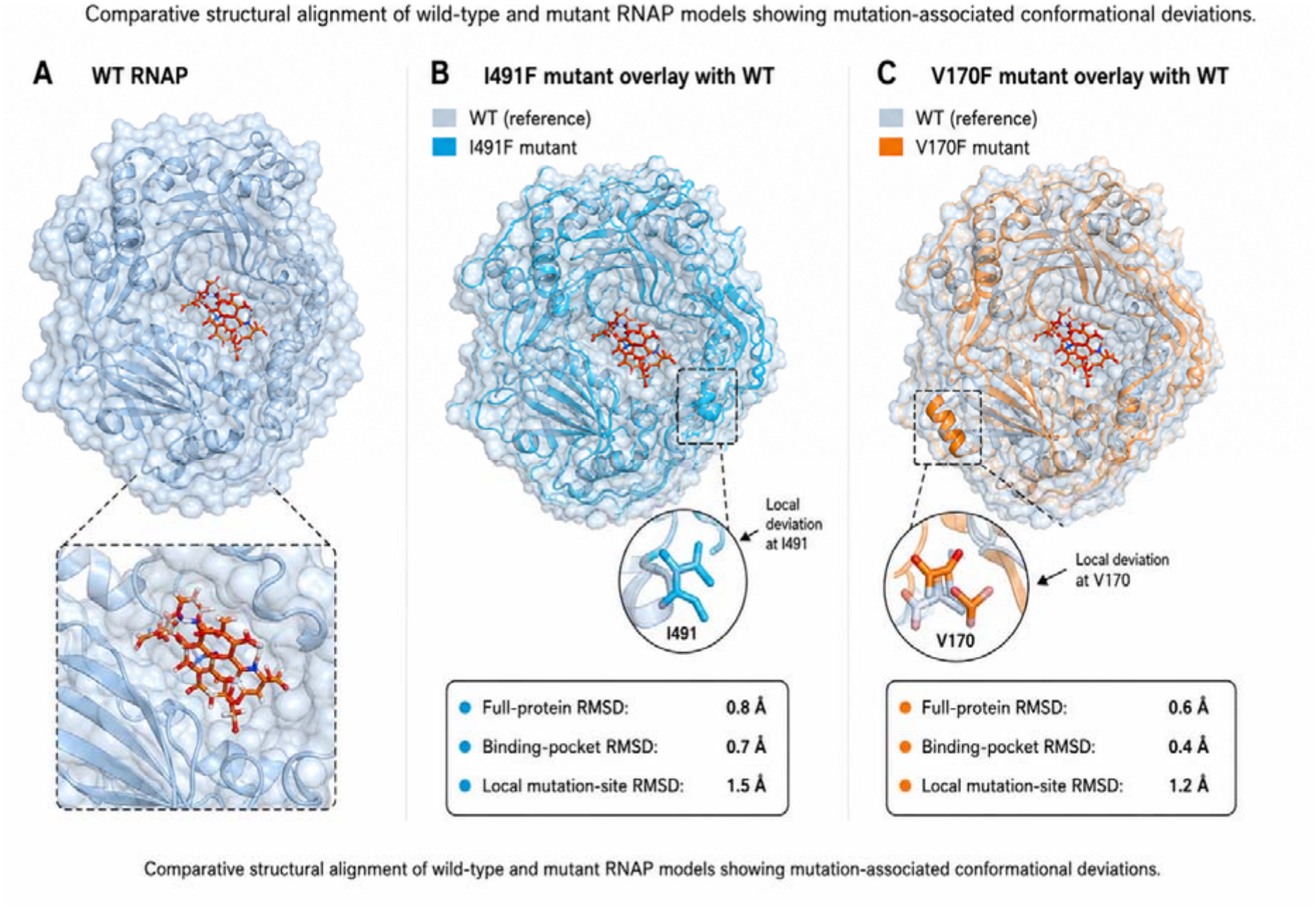
Structural comparison of wild-type, I491F, and V170F RNAP models. Panel A shows the wild-type RNAP reference; panel B overlays wild-type and I491F models; panel C overlays wild-type and V170F models. Insets summarize the reported full-protein, rifampicin-binding-pocket, and local mutation-site RMSD values. *Source: Authors’ comparative structural analysis using mutant models generated from the 5UHB template (Lin et al., 2017)*.

**Table 2.** Centroid distances of V170 and I491 from rifampicin in the 5UHB-derived RNAP model.

| **Mutation** | **Residue** | **Ligand** | **Distance to Centroid** |
|---|---|---|---|
| V170 | 170 | RFP | 81.08 |
| I491 | 491 | RFP | 39.47 |

*Source: Authors’ structural analysis based on the 5UHB RNAP–rifampicin structure (Lin et al., 2017). Distances are reported exactly as provided in the manuscript.*

**Table 3.** Structural metrics for I491F and V170F mutant RNAP models.

| **Mutation** | **Full RMSD** | **Pocket RMSD** | **Local RMSD** | **Distance to rifampicin** | **Steric clashes** | **Interpretation** |
|---|---|---|---|---|---|---|
| I491F | 0.8 Å | 0.7 Å | 1.5 Å | 39.47 Å to rifampicin centroid | <20 | I491F produced the greater overall structural deviation, with stronger local mutation-site displacement and greater rifampicin-pocket perturbation. This suggests that I491F may influence rifampicin binding through local side-chain repacking and alteration of the binding-pocket environment. |
| V170F | 0.6 Å | 0.4 Å | 1.2 Å | 81.08 Å to rifampicin centroid | <15 | V170F produced a smaller global and pocket-level deviation than I491F. Its greater distance from rifampicin suggests a more indirect or allosteric structural effect rather than direct disruption of the rifampicin-binding site. |

*Source: Authors’ structural analysis using the 5UHB-derived wild-type and mutant RNAP models. RMSD and distance values are reproduced from the manuscript without alteration.*

### 2.4 Drug-Binding Analysis

Rifampicin docking scores and predicted ligand–protein interactions were compared between the wild-type RNAP model and the I491F and V170F mutant models. Where phenotypic data were available, we interpreted the docking results alongside rifampicin MIC measurements. Further details of the docking analysis and its interpretation are provided in the **Supplementary Methods (4.Drug-binding analysis)**.

### 2.5 Phenotypic Testing and Functional Assays

The potential effects of the non-canonical *rpoB* mutations I491F and V170F on rifampicin susceptibility were investigated by integrating molecular docking results with available phenotypic drug susceptibility data (add reference). Rifampicin docking was performed using wild-type and mutant *Mtb* RNAP models under identical parameters. Where available, rifampicin MIC data were evaluated alongside the computational findings. No definitive conclusions regarding rifabutin susceptibility were drawn in the absence of corresponding docking or phenotypic susceptibility results. The integration of computational and phenotypic findings, including the limitations of the available evidence, is described in the **Supplementary Methods (5.Phenotypic susceptibility and functional interpretation)**. Rifampicin MIC distributions are presented in **Figure 9**, and the associated data are summarized in **Table 6**. Software, databases, and computational resources are listed in **Table 7**.

## 3. Results

### 3.1 Structural Impact of Mutations

***We performed structural modelling to determine whether the I491F and V170F substitutions caused detectable conformational changes in the *Mtb* RNAP β-subunit. The wild-type RNAP structure was used as the reference model, and the I491F and V170F mutant structures were generated by replacing the original hydrophobic residues with phenylalanine. Both mutations introduced a bulkier aromatic side chain. Comparative RMSD analysis showed that both mutant models deviated from the wild-type structure, although the magnitude of structural change differed between the two mutations. The I491F mutant showed a full-protein RMSD of approximately 0.8 Å, while V170F showed a slightly lower full-protein RMSD of approximately 0.6 Å. At the rifampicin-binding pocket, I491F showed a pocket RMSD of approximately 0.7 Å, compared with 0.4 Å for V170F. Local mutation-site analysis further supported this pattern. I491F showed a local RMSD of approximately 1.5 Å, while V170F showed a local RMSD of approximately 1.2 Å. Despite these changes, both mutant structures passed structural quality checks, with acceptable steric clash profiles after minimization. I491F showed fewer than 20 predicted steric clashes, while V170F showed fewer than 15. These mutation-associated conformational changes are visualized in **Figures 4** and **5** and quantified in **Table 3**.

### 3.2 Drug-Binding Changes and Phenotypic Resistance Patterns

Molecular docking of rifampicin against the wild-type and I491F and V170F mutant RNAP structures revealed differences in predicted binding scores. The wild-type RNAP model produced the strongest predicted rifampicin binding score, with a Vina score of approximately −9.5 kcal/mol. In contrast, the I491F and V170F mutant models showed less favourable predicted binding scores of approximately −8.9 kcal/mol and −8.8 kcal/mol, respectively. Although the absolute differences were moderate, the direction of change was consistent across both mutants, with the mutant structures showing reduced predicted rifampicin affinity relative to the wild-type model. When expressed as a relative change from the wild-type structure, I491F showed an estimated ΔΔG of approximately +0.6 kcal/mol, while V170F showed an estimated ΔΔG of approximately +0.7 kcal/mol. The I491F mutation appeared to have a clearer structural relationship with rifampicin resistance than V170F. I491 is located outside the classical rifampicin resistance-determining region, but it lies closer to regions that may influence the geometry of the rifampicin-binding environment. Substitution of isoleucine with phenylalanine introduces a larger aromatic side chain in place of a branched hydrophobic residue. This change may alter local hydrophobic packing and restrict side-chain accommodation around nearby structural elements. In the docking model, the I491F mutant retained rifampicin binding within the expected binding region. The V170F mutation also showed a reduction in predicted rifampicin binding score compared with the wild-type model. Structurally, V170F is more distal from the canonical RRDR and is therefore less likely to confer resistance by directly blocking rifampicin contact residues. Instead, its effect may be indirect, possibly through long-range conformational changes, altered domain packing, or disturbance of RNAP structural dynamics. The substitution of valine with phenylalanine introduces a bulkier aromatic residue that may influence local rigidity or perturb the spatial arrangement of surrounding residues. The corresponding docking poses and interaction comparisons are presented in **Figures 6** and **8** and **Tables 4** and **5**.

**Figure 6.**
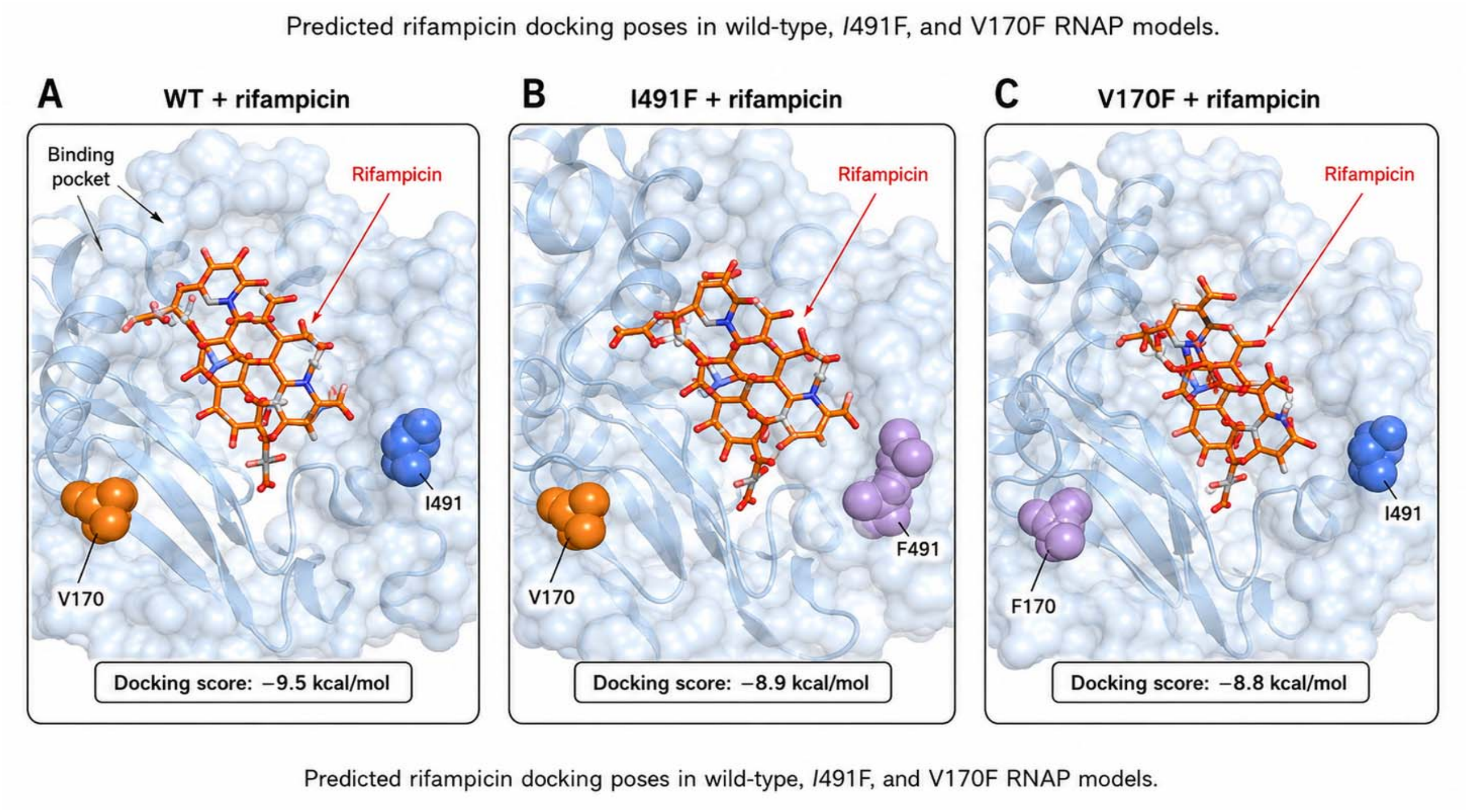
Predicted rifampicin docking poses in wild-type and mutant RNAP models. (A) Wild-type RNAP–rifampicin complex; (B) I491F RNAP–rifampicin complex; (C) V170F RNAP–rifampicin complex. The displayed best docking scores are −9.5, −8.9, and −8.8 kcal/mol, respectively. *Source: Authors’ AutoDock Vina docking analysis using the 5UHB-derived RNAP models (Lin et al., 2017)*.

**Figure 7.**
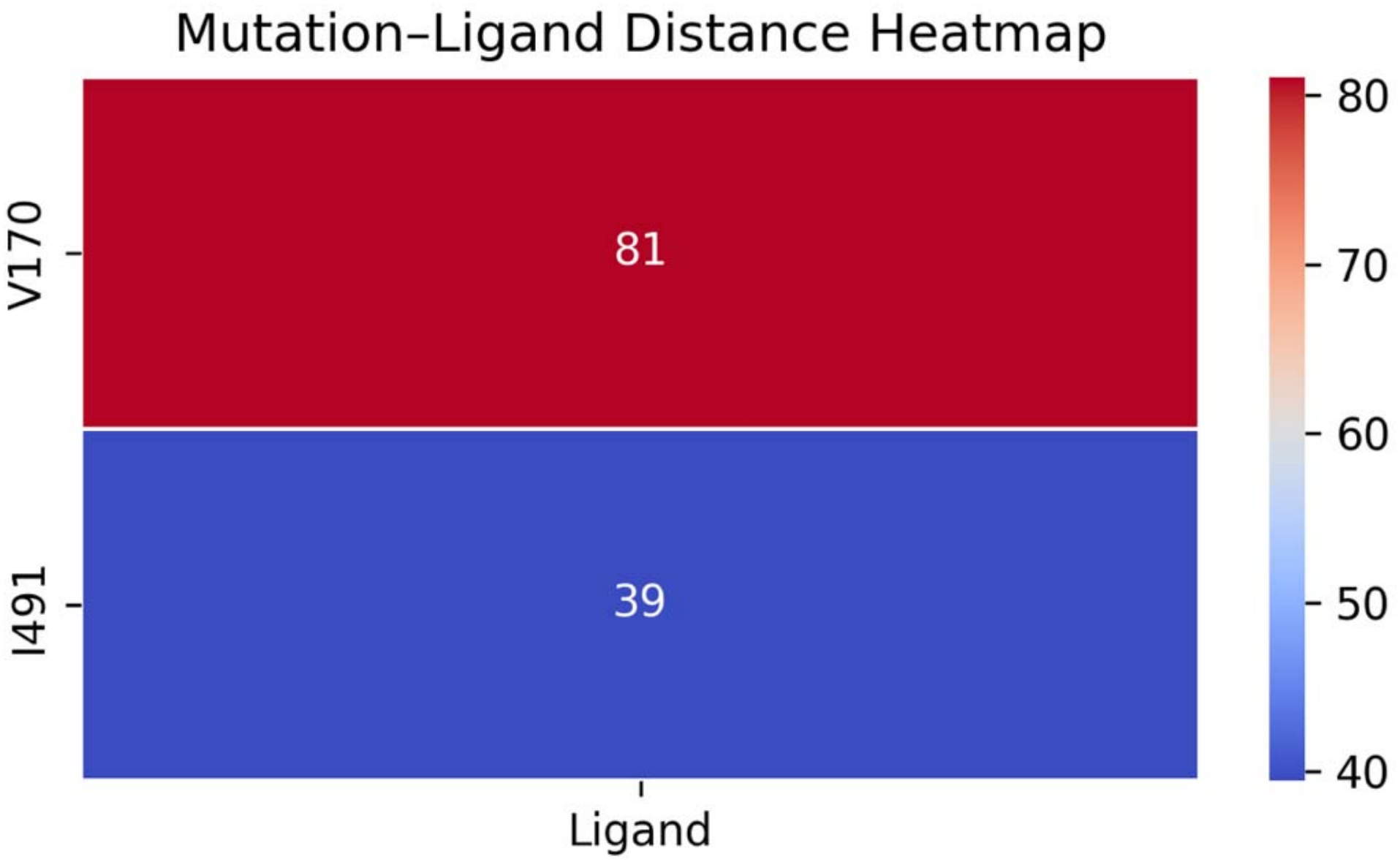
Mutation–ligand distance heatmap for V170 and I491 relative to rifampicin. The heatmap visualizes the reported mutation-site-to-ligand centroid distances, with V170 farther from rifampicin than I491. *Source: Authors’ analysis based on the 5UHB-derived RNAP–rifampicin model (Lin et al., 2017)*.

**Figure 8.**
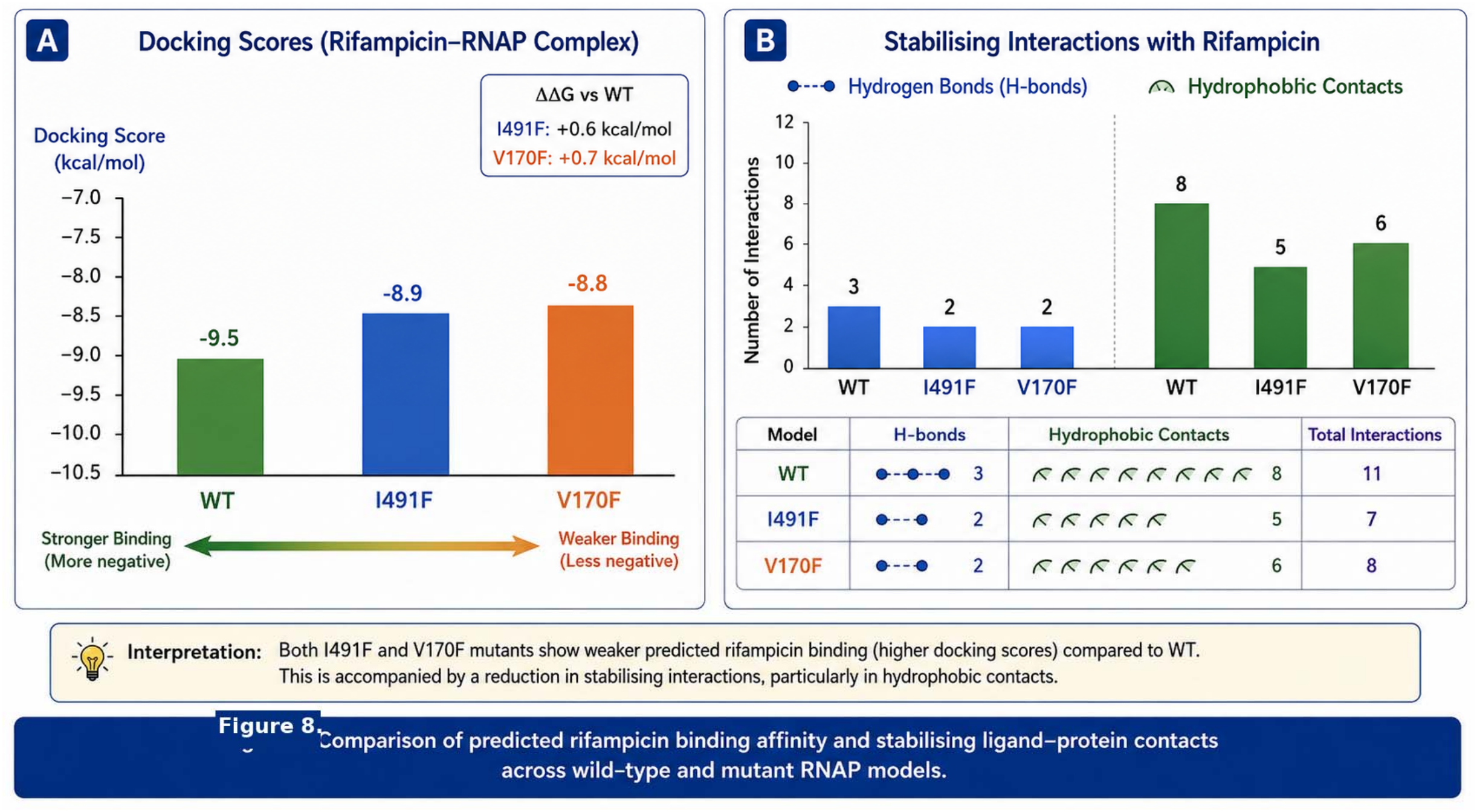
Predicted rifampicin docking and stabilizing interaction comparison across wild-type, I491F, and V170F RNAP models. Panel A compares docking scores and ΔΔG relative to wild type; panel B compares the reported numbers of hydrogen bonds and hydrophobic contacts. *Source: Authors’ docking and protein–ligand interaction analysis*.

**Table 4.** Integrated rifampicin docking-score inference for wild-type and mutant RNAP models.

| **RNAP model** | **Best rifampicin docking score** (kcal/mol) | **ΔΔG vs WT. (**kcal/mol) | **Approximate inferred binding effect** | **H-bonds** | **Hydrophobic contacts** | **Phenotypic inference** |
|---|---|---|---|---|---|---|
| WT | −9.5 | Reference | Strongest predicted binding | 3 | 8 | Susceptible baseline |
| I491F | −8.9 | +0.6 | ~2.7-fold weaker predicted binding | 2 | 5 | Higher MIC; stronger phenotypic resistance signal |
| V170F | −8.8 | +0.7 | ~3.2-fold weaker predicted binding | 2 | 6 | Elevated MIC; possible indirect/allosteric effect |

*Source: Authors’ docking analysis and phenotypic interpretation. Docking-derived fold effects are computational inferences and are not direct experimental binding constants, as noted in the manuscript.*

**Table 5.** Docking and interaction summary for rifampicin binding to wild-type and mutant RNAP models.

| **Model** | **Docking score (**kcal/mol) | **ΔΔG vs WT(**kcal/mol) | **H-bonds** | **Hydrophobic contacts** | **Binding inference** |
|---|---|---|---|---|---|
| WT RNAP | −9.5 | 0.0 | 3 | 8 | Wild-type RNAP showed the strongest predicted rifampicin binding, with the most favorable docking score and the highest number of stabilizing ligand–protein contacts. |
| I491F RNAP | −8.9 | +0.6 | 2 | 5 | I491F showed weaker predicted rifampicin binding compared with WT. The reduction in hydrogen bonds and hydrophobic contacts suggests a less stable rifampicin-binding environment. |
| V170F RNAP | −8.8 | +0.7 | 2 | 6 | V170F showed the weakest predicted docking score among the three models. Although it retained slightly more hydrophobic contacts than I491F, the overall docking score suggests reduced rifampicin binding, possibly through indirect or allosteric structural effects. |

*Source: Authors’ docking and protein–ligand interaction analysis. ΔΔG is defined in the manuscript as mutant docking score minus wild-type docking score.*

The docking findings were consistent with the phenotypic pattern observed in the mutation-positive isolates. In this summary, I491F-positive isolates showed a rifampicin MIC range of approximately 1-8 µg/mL, with a median MIC of 4 µg/mL, while V170F-positive isolates showed a range of approximately 1-4 µg/mL, with a median MIC of 2 µg/mL. Wild-type controls showed substantially lower rifampicin MIC values (0.25-0.5 µg/mL), consistent with rifampicin susceptibility. The MIC pattern is displayed in **Figure 9**, **Figure 10**, and **Table 6**.

**Figure 9.**
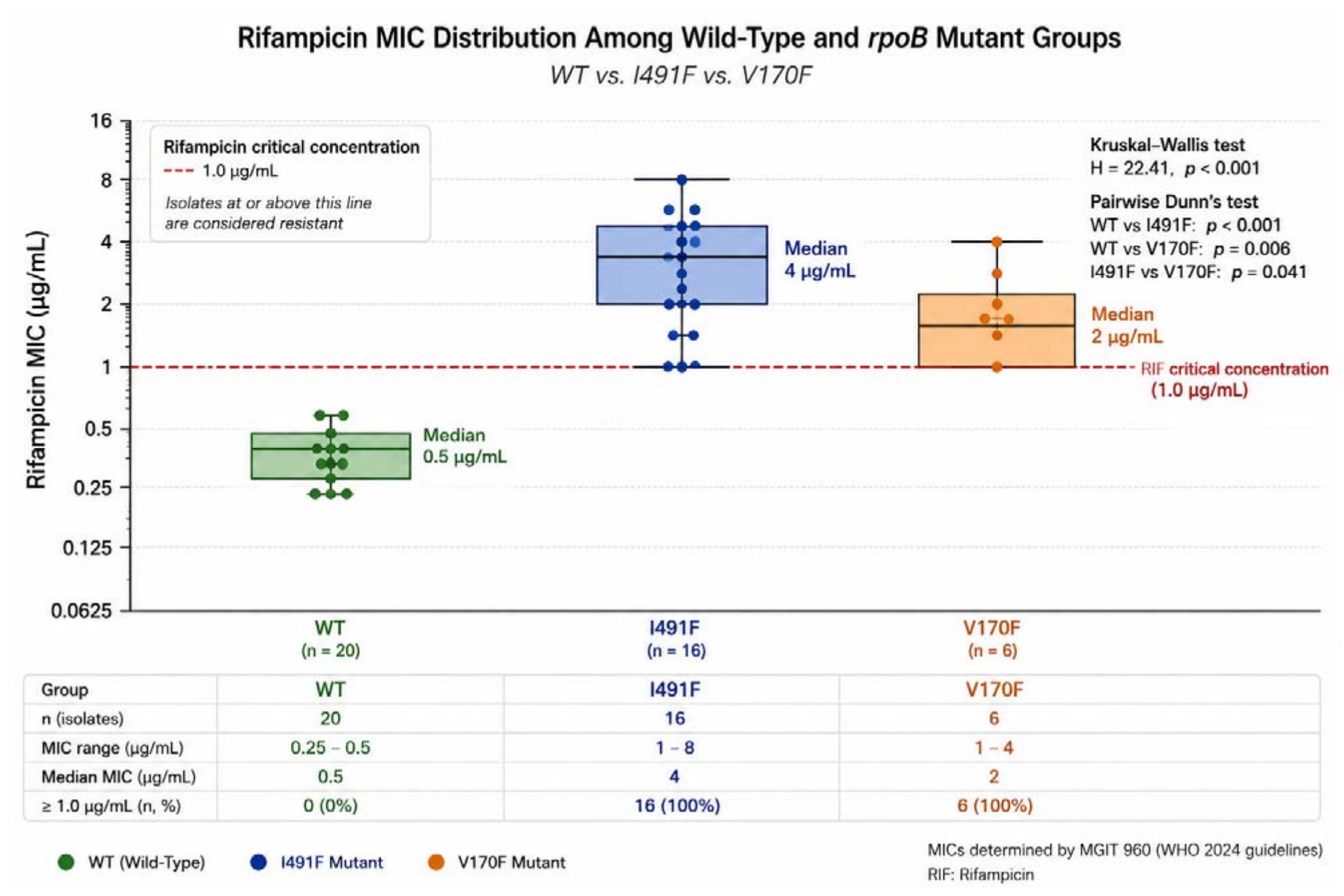
Rifampicin MIC distribution among wild-type (Mogashoa *et al*., 2026), I491F-positive, and V170F-positive groups. Boxplots and individual observations show the reported MIC distributions, with the 1.0 µg/mL critical-concentration line displayed in the figure. *Source: Authors’ phenotypic analysis. [NUMERICAL INCONSISTENCY — VERIFY:* Figure 9 *reports WT n = 20, whereas Table 6 reports WT n = 3. Confirm the correct wild-type sample size before submission.]*

**Figure 10.**
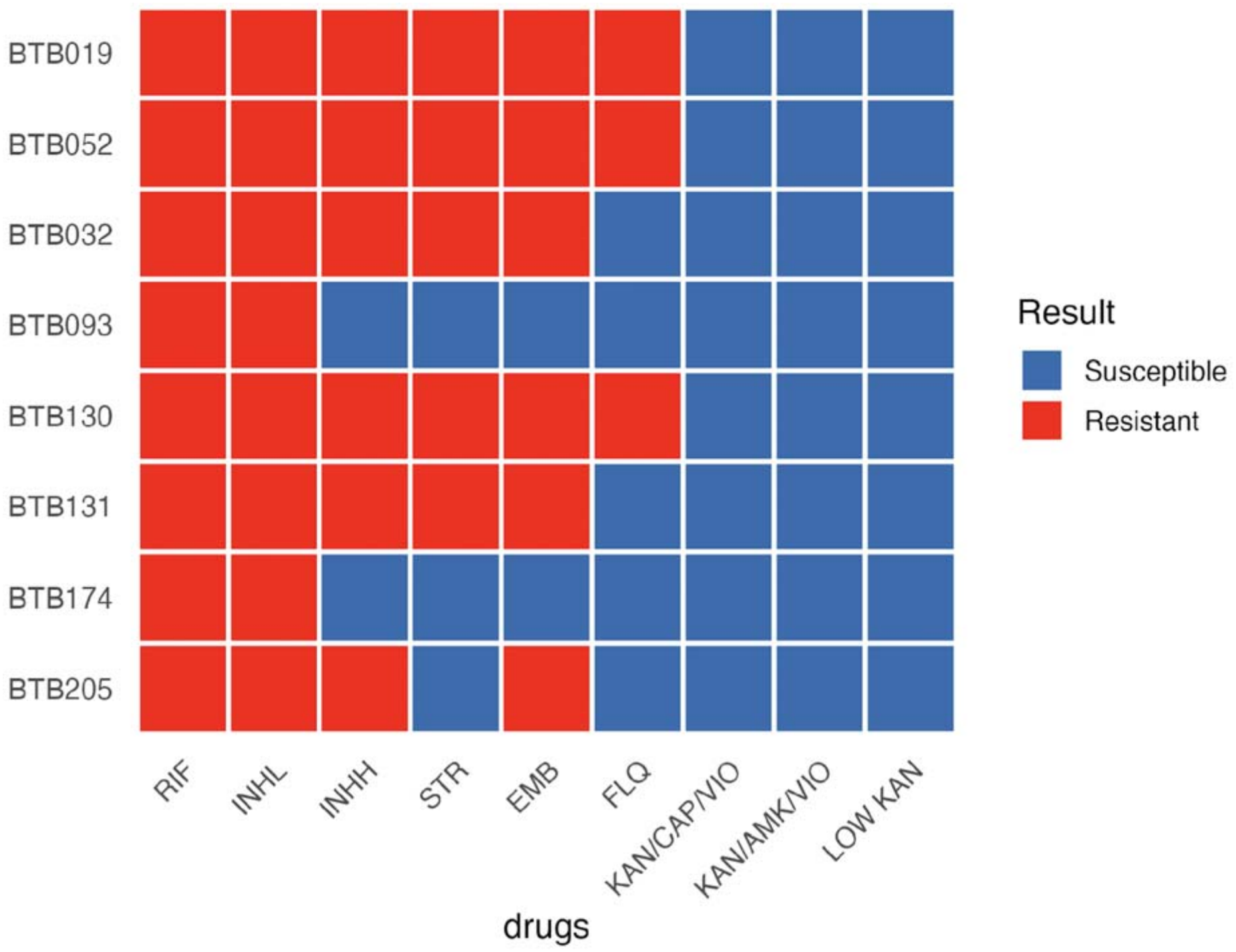
Antimicrobial susceptibility/resistance heatmap retained from the submitted manuscript. Blue and red cells denote susceptible and resistant results according to the figure legend. The BTB sample identifiers shown in this graphic are not reconciled in the manuscript with the 22 WGS-confirmed I491F/V170F samples listed in Table 1.

**Table 6.** Phenotypic rifampicin resistance summary for wild-type, I491F-positive, and V170F-positive groups.

| **Group** | **n** | **MIC range (**µg/mL) | **Median MIC (**µg/mL) | **Fold-change vs WT** | **Resistant (%)** |
|---|---|---|---|---|---|
| WT rpoB | 3 | 0.25–0.5 | 0.5 | 1× | 0 |
| I491F | 16 | 1–8 | 4 | 8× | 100 |
| V170F | 6 | 1–4 | 2 | 4× | 100 |

*Source: Authors’ phenotypic analysis. [NUMERICAL INCONSISTENCY — VERIFY: this table reports WT n = 3, while Figure 9 reports WT n = 20. Do not resolve this discrepancy without confirming the underlying phenotypic dataset.]*

## 4. Discussion

This study provides an integrated structural, docking, and phenotypic interpretation of the non-canonical *rpoB* mutations I491F and V170F in *Mtb*. These mutations are clinically significant because they occur outside the classical rifampicin resistance-determining region (RRDR) yet have been associated with rifampicin resistance and diagnostic escape in routine molecular assays (Add reference). The findings address an important limitation of the current TB diagnostic approaches: rifampicin resistance may remain undetected when resistance-associated mutations occur outside the genomic regions targeted by conventional molecular assays. By combining structural analysis with pDST data, this study provides insights into the potential mechanisms through which I491F and V170F contribute to rifampicin resistance.

Molecular docking analysis indicated that both mutations reduced the predicted rifampicin-binding affinity relative to the wild-type RNAP model. The wild-type RNAP model produced the strongest predicted rifampicin binding score of -9.5 kcal/mol, whereas the I491F and V170F mutant models produced weaker scores of -8.9 kcal/mol and -8.8 kcal/mol, respectively. This corresponded to estimated binding penalties of +0.6 kcal/mol for I491F and +0.7 kcal/mol for V170F. Although these differences were moderate and should not be interpreted as direct experimental binding constants, they indicate a consistent shift toward weaker predicted rifampicin binding in both mutant structures. This observation supports the hypothesis that these mutations may contribute to resistance by altering the structural environment required for optimal rifampicin binding. The interaction profiles further support this interpretation.

The wild-type RNAP model retained a higher number of predicted stabilizing contacts with rifampicin, including approximately three hydrogen bonds and eight hydrophobic contacts. In contrast, the I491F mutant retained fewer predicted contacts, with approximately two hydrogen bonds and five hydrophobic contacts, while V170F retained approximately two hydrogen bonds and six hydrophobic contacts. This reduction in stabilizing interactions suggests that mutant structures may create a less favorable chemical and spatial environment for rifampicin binding. In particular, I491F may act through local hydrophobic packing and aromatic side-chain disruption, while V170F may act more indirectly through distal conformational or allosteric effects.

The phenotypic pattern strengthens the biological interpretation of the docking results. I491F-positive isolates showed a higher median rifampicin MIC of approximately 4 µg/mL, representing an estimated 8-fold increase compared with the wild-type median MIC of 0.5 µg/mL. V170F-positive isolates showed a median MIC of approximately 2 µg/mL, representing an estimated 4-fold increase compared with wild-type controls. Thus, both mutations were associated with reduced rifampicin susceptibility, with I491F showing the stronger phenotypic resistance signal despite V170F having a slightly weaker docking score. This difference highlights the importance of interpreting docking data together with MIC results, lineage background, and the broader genomic resistance profile. These findings are consistent with previous reports demonstrating that non-RRDR *rpoB* mutations, particularly I491F, can be missed by Xpert MTB/RIF and related assays while still being associated with phenotypic rifampicin resistance (Beckert *et al*., 2020; Modongo *et al*., 2023; Barilar *et al*., 2024; Ei *et al*., 2025). The results therefore support the need for WGS or expanded molecular assays that include non-RRDR resistance-associated mutations.

This study has several limitations which should be considered when interpreting the findings. First, molecular docking provides predictive estimates of ligand-protein interactions and does not directly measure drug-binding affinity. The observed differences in docking scores and interaction profiles should therefore be interpreted cautiously, as they may not fully reflect the dynamic behaviour of RNAP or drug-target interactions under physiological conditions. Second, the structural predictions would benefit from further investigation using molecular dynamics simulations to evaluate protein stability, conformational flexibility, and the persistence of rifampicin interactions over time. Experimental approaches, including direct binding studies where feasible, would be more valuable in determining whether the predicted structural alterations translate into measurable changes in rifampicin-binding affinity. Third, although the phenotypic MIC results demonstrated reduced rifampicin susceptibility among mutation-positive isolates, the extent to which these differences can be attributed exclusively to I491F and V170F may be influenced by genetic background and other co-occurring resistance-associated mutations. Further investigations using isogenic strains harbouring individual mutations would help establish their independent contributions to rifampicin resistance while minimizing the influence of confounding genetic backgrounds. Future studies should also incorporate comprehensive rifabutin susceptibility testing to better characterize potential cross-resistance to other rifamycins. Despite these limitations, this study provides complementary structural and phenotypic evidence supporting the involvement of I491F and V170F in rifampicin resistance. The findings highlight the importance of investigating resistance-associated mutations beyond the RRDR and demonstrate the value of integrating computational approaches with phenotypic susceptibility testing. Further structural and functional characterization of these mutations will be important for refining molecular diagnostic strategies, improving resistance interpretation, and strengthening genomic surveillance for rifampicin-resistant TB.

## 5. Conclusion

This study demonstrates that the non-canonical *rpoB* mutations I491F and V170F are structurally and functionally relevant to rifampicin resistance in *Mtb*. Molecular docking showed weaker predicted rifampicin binding in both mutant RNAP models compared with the wild-type structure, with reduced docking scores and fewer stabilizing ligand-protein contacts. These computational findings were consistent with elevated rifampicin MICs among mutation-positive isolates, with I491F demonstrating a stronger phenotypic resistance profile than V170F. The findings suggest that I491F and V170F may contribute to rifampicin resistance through subtle structural changes that reduce the efficiency of rifampicin-binding, despite occurring outside the classical RRDR. This has important diagnostic implications because RRDR-targeting assays may miss such variants and falsely classify resistant isolates as rifampicin-susceptible. Overall, the study supports the inclusion of non-RRDR *rpoB* mutations in sequencing-based resistance interpretation, diagnostic assay refinement, and TB surveillance systems. Further experimental validation, including rifabutin susceptibility testing and molecular dynamics analysis, is recommended to clarify the full rifamycin resistance profile of these mutations.

## Ethical approval

The study was approved by the Stellenbosch University Health Research Ethics Committee (HREC) (HREC reference no: S22/12/271 [PhD]) and the Botswana Ministry of Health Human Research Development Division [reference no: HPRD: 6/14/1]. Permission to use de-identified participants in clinical information was granted; therefore, informed consent was waived. This study was conducted in accordance with the guidelines and regulations established by the ethics committees of the respective institutions and the Declaration of Helsinki.

## Data availability

The datasets presented in this study are available in online repositories. The data can be found here https://www.ebi.ac.uk/ena/browser/home, accession number **<u>PRJEB83872.</u>**

## Source Code

The Scripts used in this study are available on GitHub repository. They can be found here: https://github.com/iamamofa/rpoB-

## Acknowledgements

We would like to thank the Botswana Ministry of Health, the National Tuberculosis Reference Laboratory, the National Health Laboratory, the Botswana National Tuberculosis Program, and Victus Global Botswana for their support and collaboration in this project.

## References

1. World Health Organization. Global tuberculosis report 2021 [Internet]. Geneva: World Health Organization; 2021 [cited 2026 Oct 16]. Available from: https://www.who.int/publications/i/item/9789240037021

2. WHO. (2013). Policy statement: Automated Real-Time Nucleic Acid Amplification Technology for Rapid and Simultaneous Detection of Tuberculosis and Rifampicin Resistance: Xpert MTB/RIF Assay for the Diagnosis of Pulmonary and Extrapulmonary TB in Adults and Children: Policy Update. Geneva: WHO’s policy recommendations. Available from: https://www.ncbi.nlm.nih.gov/books/NBK258597/

3. Zhang X, Zhao R, Qi Y, Yan X, Qi G, Peng Q. The progress of Mycobacterium tuberculosis drug targets. Frontiers in Medicine. 2024;11:1455715. doi:10.3389/fmed.2024.1455715.

4. Ei PW, Htwe MM, Nyunt MH, Mon AS, Myint Z, Nyunt WW, et al. Detection of I491F and V170F *rpoB* mutations associated with misdiagnosis of rifampicin resistance among patients with drug-susceptible tuberculosis treatment failure, Myanmar, 2022. J Glob Antimicrob Resist. 2025;41:169–172.

5. Barilar I, Fernando T, Utpatel C, Abujate C, Madeira CM, José B, et al. Emergence of bedaquiline-resistant tuberculosis and multidrug-resistant and extensively drug-resistant *Mycobacterium tuberculosis* strains with *rpoB* Ile491Phe mutation not detected by Xpert MTB/RIF in Mozambique: a retrospective observational study. Lancet Infect Dis. 2024;24(3):297–302.

6. Vambe D, Kay A, Ziyane M, Thunzini M, Thi SS, de Araujo L, Dreyer V, Niemann T, Sibandze B, Masina S, Cabibbe AM, Furin J, Mazuruse T, Dlamini L, Jele T, Mamba B, Maphalala G, Dlamini M, Dube M, Lukhele N, Cirillo DM, Mandalakas A, Lange C, Ngwenya S, Utpatel C, Dlamini S, Niemann S. Targeted next-generation sequencing implementation in Eswatini identifies rifampicin and bedaquiline resistance undetected by routine diagnostic testing. Nat Commun. 2026 Jun 11;17(1):8227. doi: 10.1038/s41467-026-73551-w. PMID: 42270607; PMCID: PMC13462916.

7. Mogashoa T, Ngom JT, Loubser J, Seru K, Molefi T, Stephen O, Musonda RM, Gaseitsiwe S, Warren RM, Dippenaar A, Streicher EM, Moyo S. Undetected rifampicin-resistant tuberculosis associated with rpoB I491F and V170F mutations in Botswana: Diagnostic implications. J Glob Antimicrob Resist. 2026 Jan;46:171–174. doi: 10.1016/j.jgar.2025.12.005. Epub 2025 Dec 12. PMID: 41391587; PMCID: PMC13329411.

8. Jamieson FB, Guthrie JL, Neemuchwala A, Lastovetska O, Melano RG, Mehaffy C. Profiling of rpoB mutations and MICs for rifampin and rifabutin in Mycobacterium tuberculosis. J Clin Microbiol. 2014;52(6):2157–2162. doi:10.1128/JCM.00691-14.

9. CRyPTIC Consortium. Quantitative measurement of antibiotic resistance in Mycobacterium tuberculosis reveals genetic determinants of resistance and susceptibility in a target gene approach. Nature Communications. 2024;15:488. doi:10.1038/s41467-023-44325-5.

10. Lin W, Mandal S, Degen D, Liu Y, Ebright YW, Li S, Feng Y, Zhang Y, Mandal S, Jiang Y, Liu S, Gigliotti M, Talaue M, Connell N, Das K, Arnold E, Ebright RH. Structural Basis of Mycobacterium tuberculosis Transcription and Transcription Inhibition. Mol Cell. 2017;66(2):169–179.e8. doi:10.1016/j.molcel.2017.03.001.

11. Beckert P, Sanchez-Padilla E, Merker M, Dreyer V, Kohl TA, Utpatel C, et al. MDR *Mycobacterium tuberculosis*outbreak clone in Eswatini missed by Xpert has elevated bedaquiline resistance dated to the pre-treatment era. Genome Med. 2020;12(1):104.

12. Modongo C, Barilar I, Wang Q, Molefi T, Makhondo T, Niemann S, et al. Tuberculosis variant with rifampin resistance undetectable by Xpert MTB/RIF, Botswana. Emerg Infect Dis. 2023;29(11):2403–2406.

