## Supplementary information for "Structural and Functional Characterization of *rpoB* mutations I491F and V170F *in Mycobacterium tuberculosis*"

^1^Noguchi Memorial Institute for Medical Research, College of Health Sciences, University of Ghana, Legon, Ghana; ^2^South African Medical Research Council Centre for Tuberculosis Research, Division of Molecular Biology and Human Genetics, Faculty of Medicine and Health Sciences, Stellenbosch University, Cape Town, South Africa; ^3^Africa Centre of Excellence in Bioinformatics and Data-Intensive Sciences, Infectious Diseases Institute, Makerere University, Kampala, Uganda; ^4^Research Laboratory, Botswana Harvard Health Partnership, Gaborone, Botswana;

*Corresponding authors: Tuelo Mogashoa: [tuelomogashoa@me.com](mailto:tuelomogashoa@me.com), Justice T. Ngom: [justicengom@sun.ac.za](mailto:justicengom@sun.ac.za);

**Supplementary document**

**Supplementary methods:**

**1.Study design and rationale**

This study was designed as a follow-up structural and functional investigation of non-canonical *rpoB* mutations associated with rifampicin resistance in *Mycobacterium tuberculosis* (*M. tuberculosis*). It built on the findings of Mogashoa *et al.* (2026), who reported clinical isolates from Botswana that were initially classified as rifampicin susceptible by routine molecular diagnostic assays but subsequently confirmed as rifampicin resistant by phenotypic drug susceptibility testing (DST).

Whole-genome sequencing (WGS) identified two non-RRDR *rpoB* mutations, I491F and V170F, among the isolates. These findings provided the rationale for investigating the potential structural and functional effects of the two substitutions on RNA polymerase and rifampicin interactions. The study integrated genomic characterization, structural modelling, molecular docking, and interpretation of available phenotypic susceptibility data.

**Study population and data sources**

The study population comprised nine culture-positive *M. tuberculosis* isolates obtained from patients in the Gaborone, Francistown, Kgalagadi, and Palapye health districts of Botswana, as reported by Mogashoa *et al.* (2026). Routine molecular testing initially classified all nine isolates as rifampicin-susceptible, whereas subsequent phenotypic DST confirmed rifampicin resistance. WGS identified *rpoB* I491F in five isolates and *rpoB* V170F in four isolates.

The corresponding genomic dataset was available through the European Nucleotide Archive under accession PRJEB83872. We used the data to confirm mutations, characterize genomic backgrounds, interpret resistance profiles, and select representative sequences for structural analyses.

The analytical groups comprised isolates or genomic sequences harbouring (i) I491F, (ii) V170F, and (iii) wild-type *rpoB* without either target substitution or other major recognized rifampicin resistance-associated mutations. Where applicable, control sequences were selected to minimize differences in genetic background that could confound comparisons.

**Genomic characterization**

The genomic analysis focused on confirming the presence and identity of the I491F and V170F substitutions and examining the corresponding nucleotide and codon changes. Available metadata were reviewed to characterize lineage, sublineage, and resistance profiles.

The genetic backgrounds reported by Mogashoa *et al.* (2026) were considered when interpreting the findings. I491F was identified in five isolates belonging to sublineage 4.3.3, whereas V170F was identified in four isolates, including strains assigned to sublineages 1.2.2.2 and 4.1.1.3. These differences were considered in the interpretation of the structural findings and the relationship between genotype and phenotype. Given the small number of isolates, lineage-related observations were interpreted descriptively.

**Structural modelling and comparative analysis**

Available *M. tuberculosis* RNA polymerase structures were used as templates for mapping the target residues and generating mutant models. The positions of V170 and I491 were identified in the RNA polymerase β-subunit, and the corresponding V170F and I491F substitutions were introduced into the selected structural model.

Wild-type and mutant models were compared to investigate potential local and global structural differences, including side-chain orientation, steric compatibility, hydrophobic packing, predicted structural stability, and changes in the environment surrounding the rifampicin-binding site. Structural preparation, model selection, mutation introduction, and quality assessment were documented to support reproducibility.

Because both substitutions occurred outside the classical RRDR, their potential effects were evaluated in the context of the broader RNA polymerase structure.

**Molecular docking and rifampicin interaction analysis**

Molecular docking or comparative re-scoring was used to investigate potential differences in rifampicin interactions among the wild-type, I491F, and V170F RNA polymerase models. The analysis compared predicted binding poses, docking scores, hydrogen-bonding patterns, hydrophobic contacts, and binding-pocket geometry.

Consistent structural preparation and analysis criteria were applied across the models. Predicted differences were interpreted as evidence of potential changes in drug–target interactions rather than direct measurements of binding affinity or definitive proof of resistance. Potential indirect conformational effects were also considered where the predicted structural changes occurred outside the rifampicin-binding site.

**Phenotypic susceptibility and fitness-related interpretation**

Available phenotypic DST results were reviewed alongside the genomic and structural findings. Particular attention was given to the discordance between initial molecular classifications and subsequent phenotypic confirmation of rifampicin resistance reported by Mogashoa *et al.* (2026).

Where quantitative minimum inhibitory concentration (MIC) data were available, these were examined in relation to the identified *rpoB* mutations and the predicted structural and docking results. Additional rifampicin or rifabutin susceptibility testing and fitness-related analyses were considered only where supporting experimental data were available.

Where suitable data existed, drug-free growth characteristics or time-to-positivity measurements were reviewed as exploratory indicators of potential fitness differences. These observations were distinguished from direct experimental measurements of bacterial fitness.

**Integration and interpretation of findings**

Genomic, structural, docking, and phenotypic findings were integrated to assess whether I491F and V170F might affect RNA polymerase structure or rifampicin interactions in ways consistent with the observed resistance phenotype. Differences between the substitutions were interpreted in relation to their structural context, genomic backgrounds, and available susceptibility data.

The interpretation distinguished direct observations from computational predictions and mechanistic hypotheses. Neither the presence of a mutation in a resistant isolate nor a predicted structural or docking difference was considered sufficient, on its own, to establish causality. Conclusions were interpreted in light of the limited number of isolates and the availability of matched genomic and phenotypic data

**2.Data sources and sample selection**

The study used a curated set of *Mycobacterium tuberculosis* (*M. tuberculosis*) whole-genome sequencing (WGS) data and mutation-confirmed sample records to investigate the structural relevance of the non-canonical *rpoB* mutations I491F and V170F. The sample selection strategy was informed by Mogashoa *et al.* (2026), who reported isolates carrying these mutations that were initially classified as rifampicin susceptible by routine molecular assays but subsequently confirmed as rifampicin resistant by phenotypic drug susceptibility testing.

A total of 22 mutation-positive samples were included, comprising 16 I491F-positive samples and six V170F-positive samples. Selection was based on WGS-derived variant calls confirming the target amino acid substitution. The sample metadata included sample identifier, mutation group, codon, amino acid substitution, main lineage, sublineage, spoligotype, drug-resistance classification, analysis group, and structural-modelling priority.

**Mutation confirmation and genomic characteristics**

Samples were classified according to the presence of the target *rpoB* substitution and the corresponding codon. For both I491F and V170F, the reported mutant codon was TTC, which encodes phenylalanine. The nucleotide and amino acid annotations were used to verify consistency between the variant calls and the expected substitutions.

The I491F group comprised ERR4020182, ERR4020183, ERR4020184, ERR4020185, ERR4020186, ERR4020187, ERR4020188, ERR4020189, ERR775314, ERR779907, SAMN28463015, SAMN28463016, SAMN31143431, SAMN37527066, SRR13870419, and SRR19276633.

The V170F group comprised ERR775322, ERR779919, SAMN37527095, SRR19276634, SRR19276637, and SRR19276640.

The samples represented diverse genetic backgrounds, including lineages 1, 2, and 4. Several I491F-positive samples belonged to lineage 4 sublineages associated with LAM, T, S, or X/H spoligotype patterns, while other samples were associated with lineage 1 and EAI spoligotypes or lineage 2 and Beijing spoligotypes. Most V170F-positive samples with available lineage information belonged to lineage 4, including sublineages 4.1.1 and 4.3.3.

Lineage information was unavailable in the TB-Profiler output for SAMN37527095. This sample was retained in the mutation-positive dataset because V170F had been confirmed, but it was not selected for representative structural modelling because its lineage metadata were incomplete.

**Drug-resistance classification**

Samples were categorized according to their available drug-resistance profiles. Most were classified as multidrug-resistant tuberculosis (MDR-TB), while others were classified as extensively drug-resistant tuberculosis (XDR-TB).

The resistance classification was retained to provide context for interpreting the target mutations within the broader resistance background of each sample. Additional resistance determinants could influence the overall resistance phenotype and complicate comparisons between isolates. Mogashoa *et al.* (2026) similarly described I491F- and V170F-associated isolates in broader drug-resistant backgrounds.

The resistance classifications were used as descriptive metadata and were not, by themselves, interpreted as evidence that I491F or V170F caused the full resistance phenotype.

**Selection of representative samples for structural modelling**

Although all 22 mutation-positive samples were initially flagged for structural evaluation, six representative samples were selected for detailed modelling to reduce redundant analyses while retaining variation in mutation type, genetic background, and resistance profile.

The selected representatives were:

- **ERR4020182:** I491F, reported as a lineage 4 representative.
- **SAMN28463015:** I491F, lineage 1.
- **SAMN28463016:** I491F, lineage 2.
- **ERR775322:** V170F, lineage 4, with an XDR profile.
- **ERR779919:** V170F, lineage 4, with an MDR profile.
- **SRR19276634:** V170F, lineage 4.

This selection provided representation of both target mutations and multiple genetic or resistance backgrounds. The selection was intended to support comparative structural analysis rather than statistical comparisons between lineages or resistance categories.

**Wild-type reference and comparative structural analysis**

The wild-type RNA polymerase β-subunit served as the structural baseline against which the I491F and V170F mutant models were evaluated. The target substitutions were considered separately to facilitate comparison of their predicted structural effects.

The wild-type reference was used to assess differences in local residue environments, side-chain interactions, structural conformation, and the predicted rifampicin-binding environment. Where additional reference or clinical genomes were available and analysed, their mutation status and resistance-associated variants provided further genomic context.

The distinction between a wild-type structural reference and a wild-type clinical control was maintained. A reference structure alone was not considered equivalent to a matched clinical control genome.

**Summary of the dataset**

The final mutation-positive dataset comprised 22 WGS-derived sample records: 16 I491F-positive and six V170F-positive samples. Six representative samples were selected for detailed structural modelling based on mutation type, lineage diversity, resistance classification, and completeness of available metadata.

The characteristics of all 22 mutation-positive samples and the six selected representatives are summarized in Table 1. Their phylogenetic relationships and available genomic annotations are presented in Figure 2.

**3. Structural template selection and preparation**

The crystal structure of *Mycobacterium tuberculosis* RNA polymerase (RNAP), PDB ID: 5UHB, was retrieved from the RCSB Protein Data Bank and selected as the structural template for comparative analysis of wild-type and mutant *rpoB*. The structure contained the RNAP β-subunit and a bound rifampicin molecule, providing a reference for mapping the target residues and examining their spatial relationship with the rifampicin-binding pocket (Lin *et al*., 2017).

The structure was prepared using PyMOL. Non-essential molecules, including water molecules and extraneous heteroatoms, were removed as appropriate, while the rifampicin ligand was retained during the initial mapping procedure to preserve the reference coordinates of the binding site. The *rpoB*-containing chain was isolated, and hydrogens were added where required for subsequent structural analysis. The prepared wild-type structure was used as the reference for mutation mapping and comparative modelling.

**Mutation mapping and local structural environment**

Residues V170 and I491 were mapped onto the wild-type RNAP β-subunit using molecular visualization tools. Their positions were examined relative to the rifampicin-binding pocket, the classical rifampicin resistance-determining region (RRDR), and surrounding structural elements.

The local environments of the target residues were assessed by examining neighbouring amino acids within the specified distance from each mutation site. This analysis was used to characterize local packing and identify potential steric constraints, hydrophobic interactions, and changes in side-chain orientation associated with replacing valine or isoleucine with phenylalanine.

Particular attention was given to I491 because substitutions at this position have been associated with rifampicin resistance despite occurring outside the classical RRDR targeted by many molecular diagnostic assays (Beckert *et al*., 2020; Modongo *et al*., 2023; Barilar *et al*., 2024; Ei *et al*., 2025).

The distances between the mutation sites and the rifampicin reference position were calculated using the defined structural coordinates. Where centroid distances were reported, the relevant atoms or residues used to define each centroid were specified to ensure consistent interpretation. These measurements were used to describe spatial proximity rather than to infer direct functional effects from distance alone.

**Mutant model generation and optimization**

Single-point mutant models were generated from the wild-type RNAP structure by substituting valine at position 170 with phenylalanine (V170F) and isoleucine at position 491 with phenylalanine (I491F). Side-chain conformations were evaluated, and the selected rotamers were assessed for compatibility with the surrounding structural environment.

The resulting mutant structures were subjected to local geometry optimization to address unfavourable contacts introduced during mutagenesis. Structural preparation and optimization were applied consistently to facilitate comparison between the wild-type and mutant models.

**Structural alignment and comparative analysis**

The wild-type, V170F, and I491F structures were aligned using the *rpoB* backbone to facilitate direct comparison of their conformations. Structural differences were assessed using root mean square deviation (RMSD) at the levels of the complete β-subunit, the local region surrounding each mutation, and the rifampicin-binding region.

In addition to RMSD, the analysis examined mutation-site geometry, displacement of neighbouring residues, and potential changes in the orientation or conformation of the rifampicin-binding environment. Visual inspection was used to contextualize the quantitative measurements and identify local structural differences that might not be adequately represented by a single global RMSD value.

The structural findings were interpreted alongside the genomic and resistance-associated mutation data obtained from WGS analyses (Kohl *et al*., 2018; Phelan *et al*., 2019; WHO, 2023). The results were treated as structural predictions and were not considered, in isolation, proof of a causal resistance mechanism.

The prepared wild-type 5UHB structure is shown in **Figure 3**. Mutation mapping relative to the RRDR and rifampicin-binding region is presented in **Figure 4**, with mutation-to-rifampicin centroid distances summarized in **Table 2**. Comparative overlays of the wild-type, I491F, and V170F models are shown in **Figure 5**, and the corresponding RMSD and structural metrics are summarized in **Table 3**.

**4. Drug-binding analysis**

Rifampicin docking results were compared across the wild-type RNAP model and the I491F and V170F mutant models. For each structure, the best-ranked docking score was recorded, and the wild-type model served as the reference. The wild-type RNAP–rifampicin complex yielded a docking score of −9.5 kcal/mol, compared with −8.9 kcal/mol for I491F and −8.8 kcal/mol for V170F.

The score differences relative to the wild-type reference were calculated by subtracting the wild-type docking score from the corresponding mutant score:

[
\Delta S = S_{\mathrm{mutant}}-S_{\mathrm{wild-type}}
]

This yielded differences of +0.6 kcal/mol for I491F and +0.7 kcal/mol for V170F. The less favourable scores observed for both mutant models suggested weaker predicted docking under the conditions used. These differences represented changes in docking scores rather than experimentally determined changes in binding free energy.

**Predicted ligand–protein interactions**

The predicted rifampicin interaction profiles were examined alongside the docking scores. The wild-type model showed approximately three hydrogen bonds and eight hydrophobic contacts. The I491F model showed approximately two hydrogen bonds and five hydrophobic contacts, while the V170F model showed approximately two hydrogen bonds and six hydrophobic contacts.

These differences suggested that the mutant models exhibited fewer predicted ligand–protein contacts than the wild-type model. The reduction in hydrophobic contacts was greater for I491F, whereas V170F produced the least favourable docking score. These observations were interpreted as possible differences in the interaction environments of the two mutant models rather than evidence of distinct resistance mechanisms.

The predicted interaction counts were dependent on the structural preparation and contact-analysis criteria used. They were therefore interpreted as model-specific computational observations rather than direct measurements of binding strength.

**Integration with structural and phenotypic findings**

The docking results were interpreted alongside the comparative structural analyses and available rifampicin MIC data. The rifampicin-binding pocket RMSD was approximately 0.7 Å for I491F and 0.4 Å for V170F relative to the wild-type reference, suggesting a larger predicted local structural deviation in the I491F model under the analysis conditions used.

The reported median rifampicin MIC was approximately 4 µg/mL among I491F-positive isolates, compared with 2 µg/mL among V170F-positive isolates and 0.5 µg/mL among wild-type controls. These values corresponded to descriptive differences of eightfold and fourfold, respectively, relative to the reported wild-type median.

The higher reported median MIC for I491F was consistent with a stronger phenotypic resistance signal in that group. However, the V170F model had a slightly less favourable docking score. This difference illustrated that docking scores, structural deviations, and phenotypic MIC measurements did not necessarily produce identical rankings. The results were therefore considered complementary rather than interchangeable measures of rifampicin resistance.

The interpretation remained subject to the availability and comparability of the underlying phenotypic data, the number of isolates in each group, and the limitations of computational docking. In particular, docking scores alone could not establish changes in experimental binding affinity or demonstrate that either substitution caused the observed resistance phenotype.

**Rifabutin analysis**

Rifabutin was considered a potential additional ligand for comparative analysis of rifamycin interactions. Where rifabutin docking or MIC data were available, its predicted interaction profile or measured susceptibility could be compared across the wild-type, I491F, and V170F groups.

However, in the absence of actual rifabutin docking or susceptibility results, no conclusion was drawn regarding the relative binding of rifabutin or the rifabutin susceptibility of either mutant group. Such analyses were treated as an additional investigation rather than as a completed component of the reported results.

Representative rifampicin docking poses are shown in **Figure 6**, the spatial relationship between the mutation sites and rifampicin is shown in **Figure 7**, and the docking-score comparison is presented in **Figure 8**. Detailed interaction summaries and associated structural metrics are provided in **Tables 4** and **5**.

**5. Phenotypic susceptibility and functional interpretation**

The potential functional relevance of the non-canonical *rpoB* mutations I491F and V170F was evaluated by integrating molecular docking results with available rifampicin susceptibility data. The analysis focused on whether differences in predicted rifampicin–RNAP interactions were consistent with the phenotypic susceptibility patterns reported for mutation-positive isolates.

Rifampicin inhibits bacterial transcription through its interaction with the RNA polymerase β-subunit. Consequently, mutations that alter the drug-binding environment or influence the structural properties of RNA polymerase may contribute to reduced rifampicin susceptibility. However, the presence of a mutation outside the classical rifampicin resistance-determining region (RRDR) does not, by itself, establish its functional mechanism.

**Integration of docking and phenotypic susceptibility data**

Rifampicin docking was performed using the wild-type RNAP structure and the I491F and V170F mutant models under identical docking parameters. The wild-type model produced a Vina docking score of approximately −9.5 kcal/mol, while the I491F and V170F models produced scores of approximately −8.9 and −8.8 kcal/mol, respectively.

Relative to the wild-type model, the docking-score differences were +0.6 kcal/mol for I491F and +0.7 kcal/mol for V170F. These differences indicated less favourable predicted docking in the mutant models. They were interpreted as computational estimates rather than experimentally measured changes in binding free energy.

The docking results were interpreted alongside the available phenotypic susceptibility data. The reported rifampicin MIC range was approximately 1–8 µg/mL for I491F-positive isolates, with a median of 4 µg/mL, and approximately 1–4 µg/mL for V170F-positive isolates, with a median of 2 µg/mL. The reported MIC values for wild-type controls were approximately 0.25–0.5 µg/mL.

These distributions suggested that both mutation-positive groups exhibited reduced rifampicin susceptibility relative to the wild-type controls. The higher median MIC in the I491F group was consistent with a stronger phenotypic resistance signal in that group, despite the slightly less favourable docking score observed for V170F. This difference highlighted the fact that docking scores and MIC measurements reflect distinct properties and cannot be used interchangeably.

The interpretation accounted for potential confounding by lineage, additional resistance-associated mutations, and compensatory variants. Given the limited information provided on sample sizes and group composition, differences between the MIC distributions were treated descriptively rather than as evidence of a statistically significant mutation-specific effect.

**Interpretation of I491F and V170F**

The I491F substitution replaces isoleucine with phenylalanine, introducing a bulkier aromatic side chain that may affect local packing and the structural environment of RNA polymerase. The mutant model retained rifampicin within the expected binding region but showed a less favourable docking score than the wild-type model. Together with the reported MIC distribution, this observation supported the hypothesis that I491F was associated with reduced rifampicin susceptibility.

The V170F substitution also produced a less favourable docking score than the wild-type model. Because the substitution occurs outside the classical RRDR, its potential effects were considered in the context of the surrounding protein structure. Possible indirect conformational effects were considered hypotheses rather than demonstrated allosteric mechanisms.

The results were consistent with the broader concern that clinically relevant *rpoB* mutations outside regions targeted by some molecular assays may contribute to genotypic–phenotypic discordance. Nevertheless, the docking results alone could not establish the molecular mechanism underlying either mutation's association with rifampicin resistance.

**Rifabutin susceptibility**

Rifabutin was considered an additional drug of interest because rifamycin susceptibility may differ according to the specific *rpoB* mutation. However, no conclusions regarding rifabutin susceptibility were drawn without corresponding docking results or phenotypic MIC measurements.

Comparative rifabutin docking and phenotypic susceptibility testing would be required to determine whether either substitution was associated with differential susceptibility to rifabutin and rifampicin. Such findings would need to be interpreted using experimental susceptibility data rather than docking scores alone.

**Summary and reporting**

The integrated analysis showed that the I491F and V170F mutant models produced less favourable predicted rifampicin docking scores than the wild-type model. The reported MIC distributions were also higher in the mutation-positive groups than in the wild-type controls. These findings were consistent with an association between the two substitutions and reduced rifampicin susceptibility, but did not independently establish causality or a specific resistance mechanism.

The rifampicin MIC distributions are presented in **Figure 9** and summarized in **Table 6**. Software, databases, and computational resources used in the study are listed in **Table 7**.

**Supplementary results:**

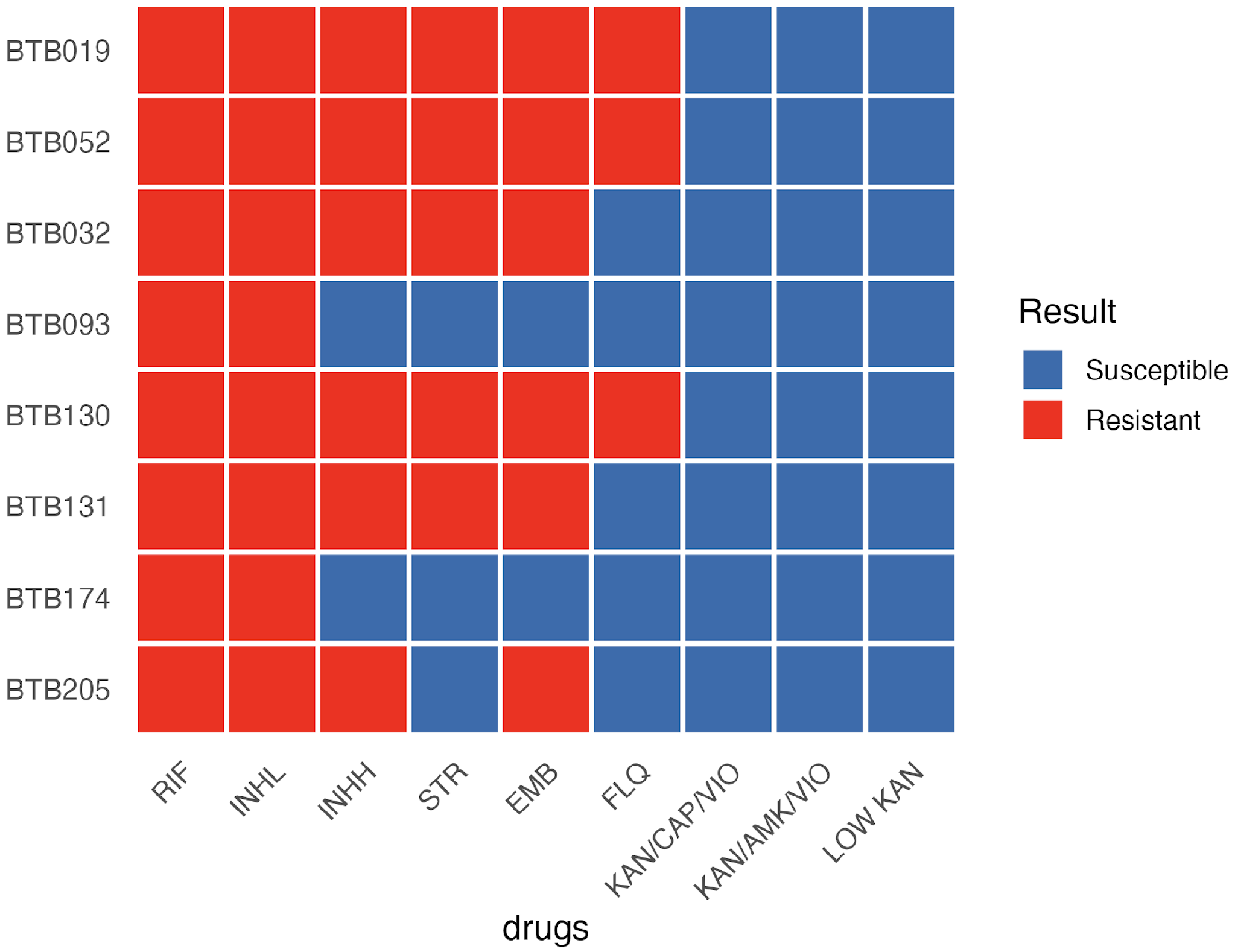

**Figure S1.** Antimicrobial susceptibility/resistance heatmap retained from the submitted manuscript. Blue and red cells denote susceptible and resistant results according to the figure legend. The BTB sample identifiers shown in this graphic are not reconciled in the manuscript with the 22 WGS-confirmed I491F/V170F samples listed in Table 1

### **References:**

- Mogashoa T, Ngom JT, Loubser J, Seru K, Molefi T, Stephen O, Musonda RM, Gaseitsiwe S, Warren RM, Dippenaar A, Streicher EM, Moyo S. Undetected rifampicin-resistant tuberculosis associated with rpoB I491F and V170F mutations in Botswana: Diagnostic implications. J Glob Antimicrob Resist. 2026 Jan;46:171-174. doi: 10.1016/j.jgar.2025.12.005. Epub 2025 Dec 12. PMID: 41391587; PMCID: PMC13329411.
- Lin W, Mandal S, Degen D, Liu Y, Ebright YW, Li S, Feng Y, Zhang Y, Mandal S, Jiang Y, Liu S, Gigliotti M, Talaue M, Connell N, Das K, Arnold E, Ebright RH. Structural Basis of Mycobacterium tuberculosis Transcription and Transcription Inhibition. Mol Cell. 2017;66(2):169–179.e8. doi:10.1016/j.molcel.2017.03.001.
- Beckert P, Sanchez-Padilla E, Merker M, Dreyer V, Kohl TA, Utpatel C, et al. MDR *Mycobacterium tuberculosis*outbreak clone in Eswatini missed by Xpert has elevated bedaquiline resistance dated to the pre-treatment era. *Genome Med*. 2020;12(1):104.
- Modongo C, Barilar I, Wang Q, Molefi T, Makhondo T, Niemann S, et al. Tuberculosis variant with rifampin resistance undetectable by Xpert MTB/RIF, Botswana. *Emerg Infect Dis*. 2023;29(11):2403–2406.
- Barilar I, Fernando T, Utpatel C, Abujate C, Madeira CM, José B, et al. Emergence of bedaquiline-resistant tuberculosis and multidrug-resistant and extensively drug-resistant *Mycobacterium tuberculosis* strains with *rpoB* Ile491Phe mutation not detected by Xpert MTB/RIF in Mozambique: a retrospective observational study. *Lancet Infect Dis*. 2024;24(3):297–302.
- Ei PW, Htwe MM, Nyunt MH, Mon AS, Myint Z, Nyunt WW, et al. Detection of I491F and V170F *rpoB* mutations associated with misdiagnosis of rifampicin resistance among patients with drug-susceptible tuberculosis treatment failure, Myanmar, 2022. *J Glob Antimicrob Resist*. 2025;41:169–172.
- Kohl TA, Utpatel C, Schleusener V, De Filippo MR, Beckert P, Cirillo DM, et al. MTBseq: a comprehensive pipeline for whole genome sequence analysis of *Mycobacterium tuberculosis* complex isolates. *PeerJ*. 2018;6:e5895.
- Phelan JE, O’Sullivan DM, Machado D, Ramos J, Oppong YEA, Campino S, et al. Integrating informatics tools and portable sequencing technology for rapid detection of resistance to anti-tuberculous drugs. *Genome Med*. 2019;11(1):41.
- World Health Organization (WHO). *Catalogue of mutations in Mycobacterium tuberculosis complex and their association with drug resistance*. 2nd ed. Geneva: WHO; 2023.
